# Advancing microbial protein production: screening for a high-efficiency acetate-assimilating yeast strain

**DOI:** 10.64898/2026.12.22.776118

**Authors:** Hyunjin Kim, Dafni Minopoulou, Alfred Michael Spormann, Lisa Marie Schmitz, Largus T. Angenent

## Abstract

Power-to-protein systems convert CO_2_ and renewable electricity into microbial protein via acetate, but traditional hosts, such as *Saccharomyces cerevisiae*, exhibit relatively low biomass yields and production rates. We screened 12 yeasts on acetate and identified *Cyberlindnera jadinii* as a high-efficiency platform. Under steady-state chemostat conditions, *C. jadinii* outperformed *S. cerevisiae*, achieving a 1.5-fold higher thermodynamic energy transfer efficiency (ε = 0.47) and a superior biomass yield per energy input into water electrolysis (20.39 mg_biomass_ kJ^-1^). Despite a physiological trade-off between rapid growth and cellular protein density, 152 g of *C. jadinii* dry biomass per day would meet the WHO/FAO/UNU safe protein intake for an average adult. These findings highlight that *C. jadinii* is, thus, a promising host for power-to-protein processes.

## Introduction

Traditional food production is a major contributor to climate change, accounting for 34% of anthropogenic greenhouse gas emissions, with land use and agricultural production being the primary drivers [1]. In particular, protein production from livestock places a profound burden on the environment because 77% of global agricultural land is dedicated to animal-based foods [2]. As a sustainable alternative, **microbial protein** or single-cell protein has emerged as a key biotechnological solution [3, 4]. Single-cell protein refers to microbial biomass, such as bacteria, yeasts, or microalgae, which can contain up to 83% crude protein [5–8]. The UK-based company Marlow Foods (the producer of Quorn®), for example, uses the filamentous fungus *Fusarium venenatum* to produce single-cell protein [9]. The environmental efficiency of single-cell protein is noteworthy: producing 1 kg of Quorn® product emits only 2.5 kg of CO_2_-equivalents and requires 0.8 m^2^a of land [10, 11]. In comparison, beef production generates 9-129 kg of CO_2_-equivalents and utilizes 7-420 m^2^a of land per kg of product, depending on the production system [12]. Even compared to plant-based alternatives, such as the pea-protein-based Beyond Burger® (3.35 kg CO_2_-equivalents, 3.97 m^2^a land) [13], single-cell protein offers a substantially smaller environmental footprint, with minimal land requirements [14].

To establish such sustainable food production systems, a promising biotechnology platform is the two-stage **power-to-protein** process. For this system, renewable electricity is used to electrolyze water, generating H_2_ and O_2_ before a two-stage bioreactor. In the first stage, anaerobic acetogens, such as *Clostridium ljungdahlii*, convert CO_2_ and H_2_ into acetate *via* the Wood-Ljungdahl pathway. In the second stage, a yeast, such as *Saccharomyces cerevisiae,* assimilates this acetate as an energy and carbon source for aerobic growth, including protein production, possibly utilizing some of the electrolytically formed O_2_ for respiration [15]. Research by Mishra *et al.* evaluated the theoretical energy efficiency of these systems in terms of biomass yield per unit of electrical energy input into water electrolysis (mg_biomass_ kJ^-1^) [16]. Based on **thermodynamic electron-equivalent models**, direct autotrophic CO_2_ fixation through the Calvin-Benson-Bassham pathway (used by hydrogen-oxidizing bacteria) yields biomass at 9.5 mg_biomass_ kJ^-1^ in a single-stage system, whereas the acetate-mediated Wood-Ljungdahl route achieves 24.4 mg_biomass_ kJ^-1^ in a two-stage system [16–18]. Although hydrogen-oxidizing bacteria typically exhibit higher cellular **protein content** than acetate-utilizing yeasts (*e.g.*, 70% *vs*. 40%), this acetate-mediated route still provides a substantial energetic advantage on a total protein-yield basis [19, 20]. Despite the high theoretical predictions, experimental proof-of-concept results often fall short of these expectations. While a biomass yield on acetate of 0.49 g_biomass_ g_acetate_⁻¹ was proposed [16], previous two-stage power-to-protein systems studies, using *S. cerevisiae*, have reported lower experimental yields, ranging from 0.23 to 0.28 g_biomass_ g_acetate_⁻¹ [15, 20]. This discrepancy primarily arises from reliance on theoretical yield calculations that assumed an **energy transfer efficiency (ε)** of 0.60, which is defined in thermodynamic models as the fraction of energy released from substrate catabolism conserved to drive biomass synthesis [21, 22]. However, a value *ε* of 0.60 is an overestimation for aerobic yeast growth on acetate, where substantial energy is dissipated through respiration. For two-stage power-to-protein systems to become commercially viable alternative food platforms, it is crucial to close the gap between theoretical projections and actual experimental yields, optimizing both biomass production and cellular protein content.

To overcome the bioenergetic limitations of *S. cerevisiae* and maximize substrate conversion efficiency, an effective strategy is to explore non-conventional yeast strains with superior metabolic properties. A promising candidate in this respect is *Cyberlindnera jadinii*, which is formerly known as *Candida utilis* or torula yeast, and which is widely utilized in the food industry [23, 24]. *C. jadinii* has been reported to achieve higher biomass yields on acetate (g_biomass_ g_acetate_^-1^) than *S. cerevisiae* when cultivated with acetate under chemostat conditions. This superiority is attributed to its more efficient oxidative phosphorylation pathways [25]. *Yarrowia lipolytica* has also been reported to grow well on acetate as the sole carbon source [26]. However, the performance of yeast strains, such as *C. jadinii* and *Y. lipolytica*, has not been investigated as extensively as that of *S. cerevisiae* [27]. Previous studies on single-cell protein production have predominantly focused on valorizing organic waste for livestock feed [28]. Consequently, here we evaluated the largely unexplored potential of various non-*Saccharomyces* yeast strains for single-cell protein production using acetate as a primary substrate. Beyond establishing the fundamental stoichiometric and thermodynamic efficiencies, we comprehensively assessed the kinetic performance and nutritional profile of each yeast candidate under steady-state chemostat conditions. Our findings identify high-performing yeast platforms that drastically enhance both the energy efficiency of the process and the economic viability of two-stage power-to-protein systems.

## Results

### Flask experiments identified yeast species that efficiently use acetate

After a comprehensive literature review and isolation process, 12 yeast species were selected as candidates for screening for growth on acetate as the carbon source (**Table 1**). *S. cerevisiae*, which was originally chosen for acetate utilization and protein production in power-to-protein studies, was employed as the benchmark [15, 20]. These candidates comprised six strains from culture collections and six environmental isolates, which we verified by internal transcribed spacer (ITS) sequencing (**Table 1**; GenBank accession numbers QB131458– QB131463). All strains were selected based on their potential to assimilate acetate as a carbon source in defined media without complex supplements [25, 27, 29, 30].

**Table 1.**
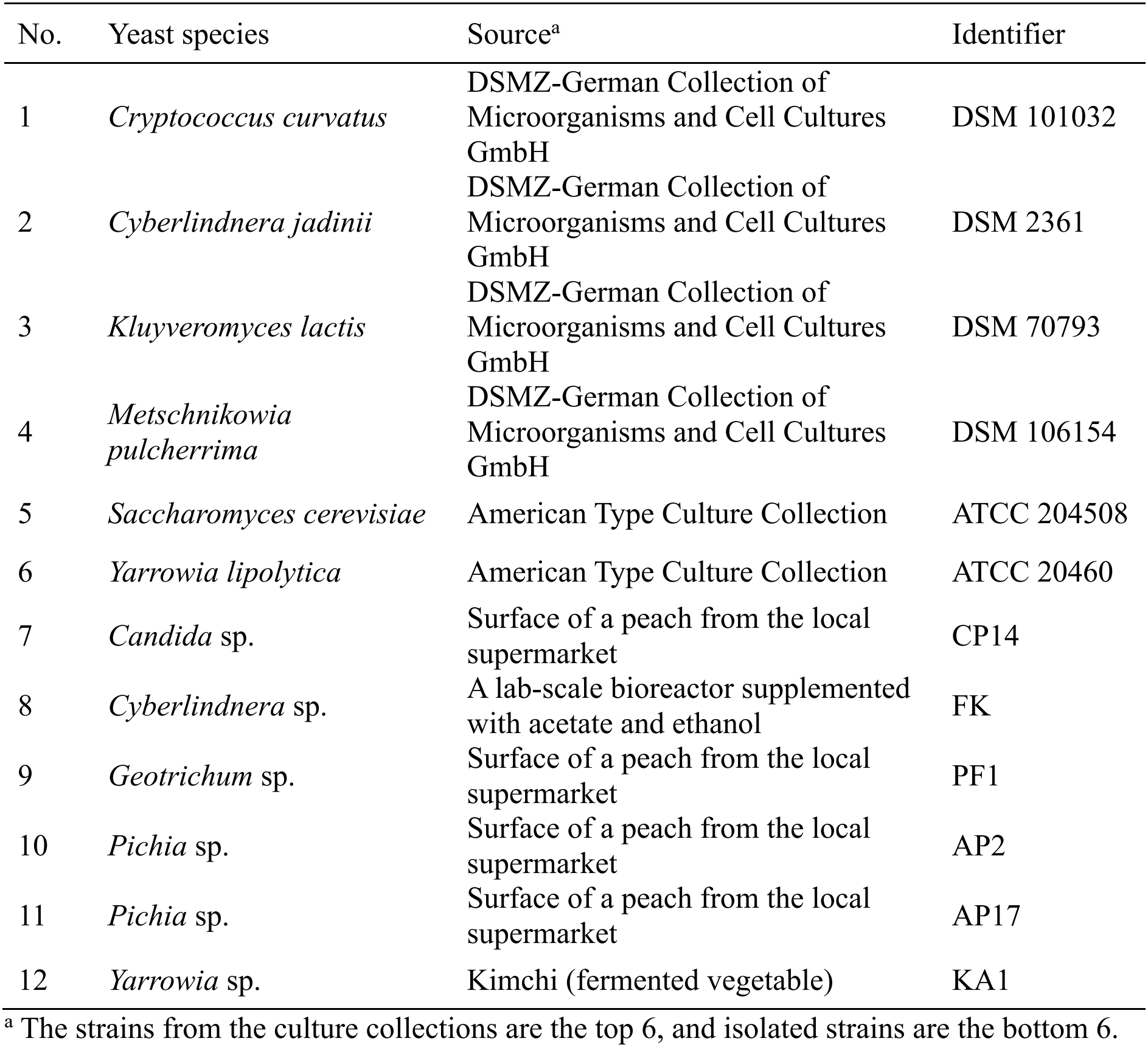
The 12 yeast species that we used for this study.

| No. | Yeast species | Source<sup>a</sup> | Identifier |
|---|---|---|---|
| 1 | *Cryptococcus curvatus* | DSMZ-German Collection of Microorganisms and Cell Cultures GmbH | DSM 101032 |
| 2 | *Cyberlindnera jadinii* | DSMZ-German Collection of Microorganisms and Cell Cultures GmbH | DSM 2361 |
| 3 | *Kluyveromyces lactis* | DSMZ-German Collection of Microorganisms and Cell Cultures GmbH | DSM 70793 |
| 4 | *Metschnikowia pulcherrima* | DSMZ-German Collection of Microorganisms and Cell Cultures GmbH | DSM 106154 |
| 5 | *Saccharomyces cerevisiae* | American Type Culture Collection | ATCC 204508 |
| 6 | *Yarrowia lipolytica* | American Type Culture Collection | ATCC 20460 |
| 7 | *Candida* sp. | Surface of a peach from the local supermarket | CP14 |
| 8 | *Cyberlindnera* sp. | A lab-scale bioreactor supplemented with acetate and ethanol | FK |
| 9 | *Geotrichum* sp. | Surface of a peach from the local supermarket | PF1 |
| 10 | *Pichia* sp. | Surface of a peach from the local supermarket | AP2 |
| 11 | *Pichia* sp. | Surface of a peach from the local supermarket | AP17 |
| 12 | *Yarrowia* sp. | Kimchi (fermented vegetable) | KA1 |

<sup>a</sup> The strains from the culture collections are the top 6, and isolated strains are the bottom 6.

Six of the 11 strains had a higher growth rate (µ, h^-1^) than *S. cerevisiae* (0.18 ± 0.03 h^-1^, mean ± SD of biological duplicates) at 30°C in flasks containing yeast nitrogen base (YNB) medium (pH 5.5), which we supplemented with 150 mM acetate as the sole carbon source (**Figure 1a**). *Pichia* sp. AP17 showed the highest average μ (0.30 ± 0.05 h^−1^) amongst all acetate-grown cultures, followed by *C. jadinii* (0.27 ± 0.03 h^-1^), *Kluyveromyces lactis* (0.27 ± 0.04 h^-1^), and *Candida* sp. CP14 (0.20 ± 0.04 h⁻¹) (**Figure 1a**). *C. jadinii* (historically cultivated as *Candida utilis*) has been studied extensively as a reliable producer of single-cell protein [31]. Using glycerol as a carbon source, *C. jadinii* has been reported to accumulate over 30 g_biomass_ l⁻¹ of dry cell weight containing approximately 40% (w/w) protein [32]. *K. lactis* has also been reported as a producer of single-cell protein using waste milk [33]. Both yeast strains have a long history of use in food science. This study confirmed that they can grow using acetate as the sole organic substrate, indicating their potential for use in the two-stage power-to-protein system. Unlike *S. cerevisiae*, which is Crabtree-positive, both strains are Crabtree-negative, which is a phenotype characterized by prioritizing respiration over fermentation [34, 35]. Although the Crabtree effect is defined under sugar-excess conditions [7], Crabtree-negative yeasts inherently maintain high respiratory flux and robust oxidative phosphorylation machinery, making them well-suited for fully oxidative growth on non-fermentable substrates such as acetate.

**Figure 1.**
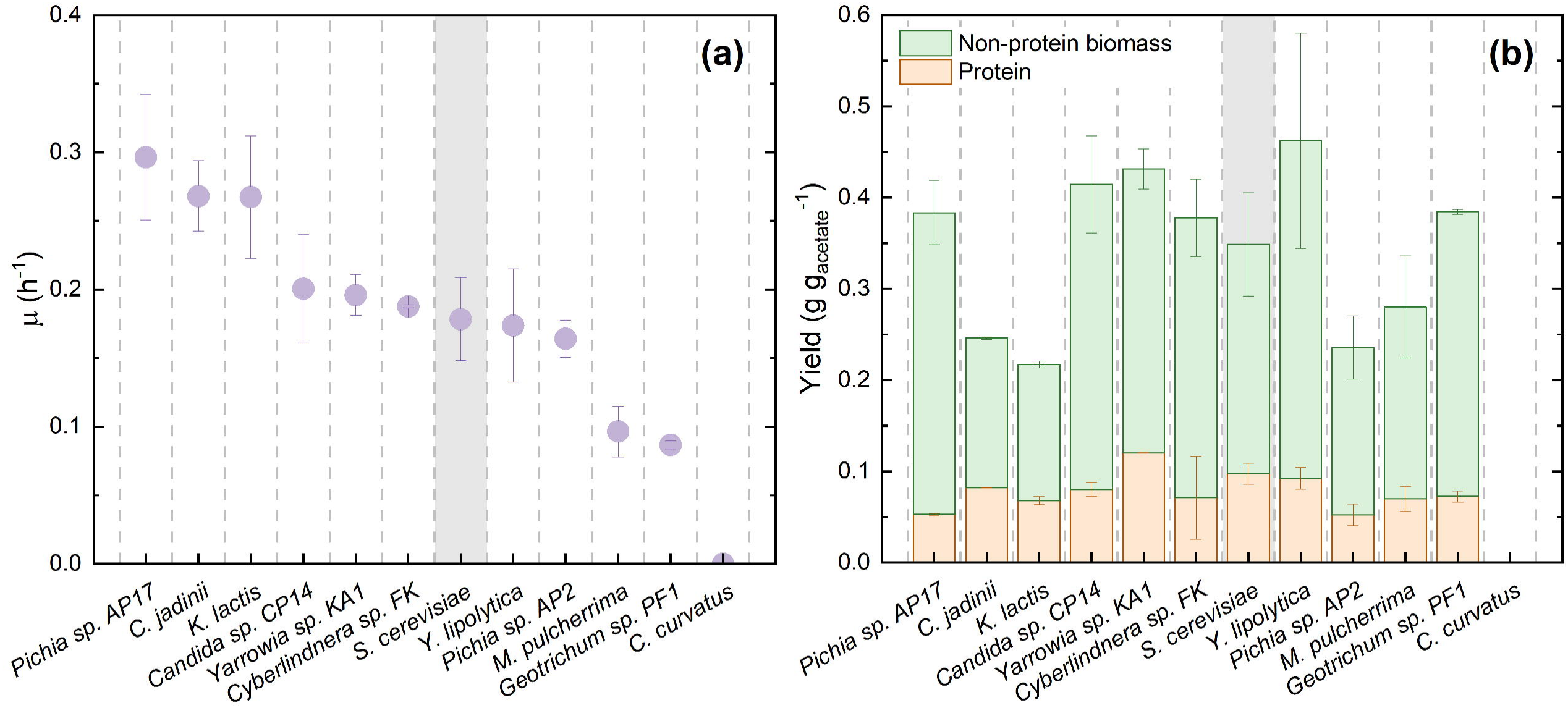
Growth performance and biomass and protein yields of the different acetate-grown yeasts in flask experiments. Strains are ordered from left to right (from high to low) by their specific growth rate that we measured at the set acetate concentration under batch conditions at pH 5.5, 30°C, with shaking at 150 rpm: (a) specific growth rate, μ (h^⁻¹^); and (b) biomass yield on acetate (g g_acetate_^⁻¹^), partitioned into protein (orange) and non-protein biomass (green). Biomass and protein measurements were taken from samples after 72 h of cultivation. Values are the mean ± standard deviation of biological duplicates (n = 2). *S. cerevisiae* is highlighted in gray as the benchmark strain.

For *Pichia* sp. AP17 and *Candida* sp. CP14, which ranked among the fastest-growing strains, we also observed high biomass yields on acetate of 0.38 ± 0.03 g_biomass_ g_acetate_^-1^ and 0.41 ± 0.06 g_biomass_ g_acetate_^-1^, respectively (**Figure 1b**). However, not all yeasts with the fastest growth rates achieved the highest biomass yields on acetate. In fact, *C. jadinii* and *K. lactis* were among the strains with the lowest biomass yields, together with *Pichia* sp. AP2 (**Figure 1b**). By contrast, *Y. lipolytica*, which is known to grow on acetate and produce lipids [36], showed the highest biomass yield on acetate (0.46 ± 0.13 g_biomass_ g_acetate_^-1^) in flasks (**Figure 1b**). Moreover, *Yarrowia* sp. KA1, which is an isolated strain belonging to the same genus as *Y. lipolytica*, showed the highest protein yield on acetate (0.12 ± 0.00 g_protein_ g_acetate_^-1^, corresponding to 27.9% of the total biomass) (**Figure 1b**). The unexpectedly low biomass yields on acetate in flasks for *C. jadinii* and *K. lactis*, compared to other yeasts (**Figure 1b**), suggested that their full metabolic potential might be suppressed by uncontrolled factors, such as pH fluctuations or limited oxygen transfer, underscoring the need for controlled bioreactor experiments.

The remaining yeast species, including *Cyberlindnera* sp. FK, *Pichia* sp. AP2, *Metschnikowia pulcherrima,* and *Geotrichum* sp. PF1, exhibited intermediate growth rates and biomass yields, comparable to the benchmark strain *S. cerevisiae* (**Figure 1a-b**). *M. pulcherrima* and *Geotrichum* sp. PF1 showed considerably lower growth rates in flasks (**Figure 1a**). Finally, *Cryptococcus curvatus* showed limited growth and negligible biomass accumulation with acetate. Although *C. curvatus* is widely recognized in the literature as an oleaginous yeast capable of utilizing acetate for lipid production [29], it failed to exhibit pertinent growth under the specific culture conditions employed in this study. This discrepancy suggests that the physiological requirements for this strain were not met by the current media composition or environmental parameters. Based on these flask experiments, all candidate species, except for *C. curvatus*, were selected for lab-scale bioreactor experiments to assess their performance under controlled environmental conditions and to maximize their biomass and protein production potential.

### Higher biomass production rates were associated with higher biomass yields in continuous cultures

To examine the selected strains under more tightly controlled conditions, the 11 selected candidates were subjected to continuous cultivation in a multi-parallel bioreactor system (**Figure S1** in the supplementary information online). The bioreactors were operated at 30°C, with agitation at 500 rpm and an aeration rate of 20 ml min⁻¹. The pH was automatically maintained at 5.5 by adding 3 M phosphoric acid (H_3_PO_4_). Although a high-concentration hydrochloric acid (HCl) solution has been used in previous studies [15], its industrial application is hindered by its corrosive nature and safety risks. The strains were compared at their respective maximum dilution rates (D), and data were collected at steady state by averaging daily sampling values to ensure statistical reliability. Given that *S. cerevisiae* typically exhibits cell washout at dilution rates exceeding 0.06 h⁻¹ [15, 20], the bioreactors in this study were operated with a stepwise increase in dilution rates to identify strains with superior kinetic stability.

In contrast to the flask experiments, the continuous bioreactor experiments revealed a generally positive correlation between the volumetric biomass production rate and yield: strains with higher volumetric production rates also tended to exhibit higher acetate conversion efficiencies (**Figure 2a-b**). Specifically, *C. jadinii*, *Candida* sp. CP14, and *Pichia* sp. AP17 emerged as top performers, achieving the highest volumetric production rates and biomass and protein yields simultaneously (**Figure 2a-b**). For 9 out of the 11 strains, the maximum steady-state dilution rates ranged from 0.042 to 0.050 h⁻¹ (**Table S1** in the supplementary information online). While the maximum growth rate of *S. cerevisiae* on acetate is reported to be 0.31 h⁻¹ [37], previous studies on the two-stage power-to-protein systems in oxygen-limiting bioreactor experiments operated at maximum steady-state dilution rates from 0.02 to 0.08 h⁻¹ [15, 20]. Thus, future work should considerably increase oxygen transfer rates to increase dilution rates and enhance the volumetric protein production rates. Regardless, the primary objective of this study was to evaluate and compare the growth performance of various yeasts under these standard, oxygen-limiting conditions.

**Figure 2.**
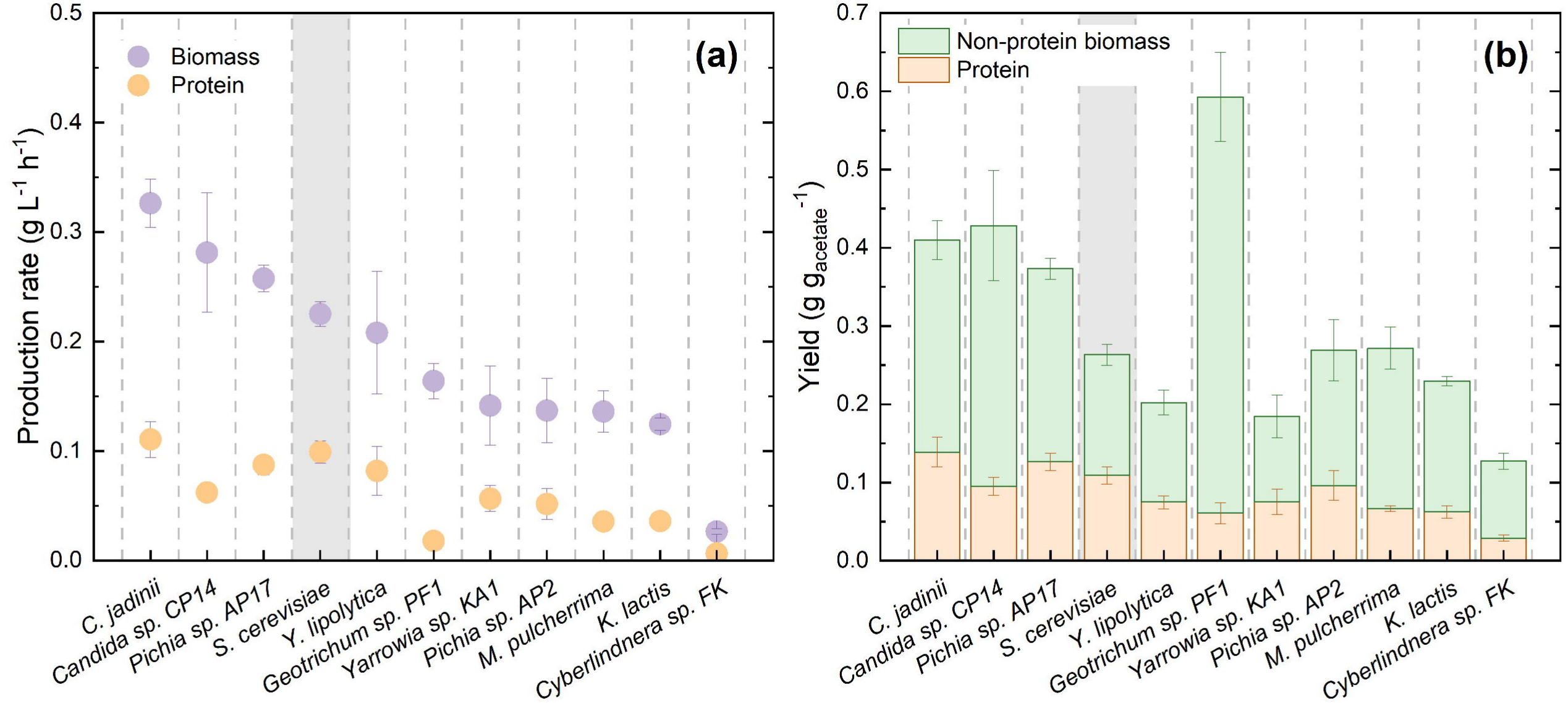
Growth performance and biomass and protein yield of the different acetate-grown yeasts under continuous culture conditions. Strains are ordered from left to right (from high to low) by their volumetric biomass production rate in bioreactor experiments at pH 5.5, 30°C, with agitation at 500 rpm and an aeration rate of 20 ml min⁻¹: (a) volumetric biomass and protein production rates (g l⁻¹ h⁻¹); and (b) biomass yield on acetate (g g_acetate_⁻¹), partitioned into protein (orange) and non-protein biomass (green). We report the steady-state performance of each strain at its maximum achievable dilution rate. Values represent the mean ± standard deviation of consecutive daily samples collected during the established steady-state period for each strain (detailed raw dataset and individual culture profiles are available in Supplementary Table S1). *S. cerevisiae* is highlighted in gray as a benchmark strain.

A notable exception was observed for *Geotrichum* sp. PF1 and *Cyberlindnera* sp. FK, which failed to maintain steady-state dilution rates above 0.017 h⁻¹ (**Table S1** in the supplementary information online). Although *Geotrichum* sp. PF1 showed a relatively high average biomass yield at a low dilution rate (**Figure 2b**), this did not translate into a high volumetric biomass production rate and showed a very low volumetric protein production rate (**Figure 2a**). *Cyberlindnera* sp. FK had the lowest volumetric production rates and yields for this bioreactor experiment (**Figure 2a**). Both strains exhibited a transition to filamentous or pseudohyphal morphology during cultivation, which is a morphological shift that promoted extensive adhesion to the sparger and internal bioreactor surfaces. This biofouling led to inconsistent aeration and eventually mechanical failure. Such behavior is consistent with the characteristics of their close taxonomic relatives, such as *Geotrichum candidum* and certain *Candida* species, which are known dimorphic yeasts capable of fungi-like filamentous growth under specific environmental cues [38, 39]. In addition to these two strains, we excluded the other five inferiorly performing strains from further investigation (**Figure 2a-b**).

We analyzed the four top-performing strains, *C. jadinii*, *Candida* sp. CP14, *Pichia* sp. AP17 and the benchmark strain *S. cerevisiae* for their kinetic behavior and physiological stability in response to stepwise increases in dilution rate (**Figure 3**). These bioreactor experiments were conducted by incrementally increasing the dilution rates. When a steep reduction in the biomass production rate indicated imminent washout, we strategically lowered the dilution rate to determine the maximum achievable steady-state dilution rate ( *D*_max_ ) for each strain. As expected for continuous chemostat cultures, the volumetric biomass production rate increased with increasing dilution rate, up to the washout boundary, for each strain (**Figure 3a-d**). *C. jadinii* achieved a stable steady-state biomass production rate of approximately 0.33 ± 0.02 g_biomass_ l^−1^ h^−1^ at a dilution rate of 0.050 h^−1^ (**Figure 3a**). For continuous cultures, each strain was run in a single reactor, and values are the mean ± SD of samples taken during the indicated operating period (**Table S1**). However, increasing the dilution rate slightly to 0.058 h^-1^ triggered pronounced fluctuations in biomass concentration (**Figure 3a**), indicating that this condition approached the critical threshold for wash-out under the tested aeration regime. For *Candida* sp. CP14, we observed yeast washout at a dilution rate of 0.050 h^−1^, necessitating a reduction to 0.042 h^−1^. We then observed an average biomass production rate of 0.28 ± 0.05 g_biomass_ l^−1^ h^−1^ during an operating period of approximately 300 h (**Figure 3b**). After this adaptation period at 0.042 h^−1^, we attempted to increase the dilution rate to 0.050 h^−1^ again. This, indeed, increased the biomass production rate for *Candida* sp. CP14 to almost 0.4 g_biomass_ l^−1^ h^−1^, but we did not operate the bioreactor long enough to achieve steady-state conditions (**Figure 3b**). For *Pichia* sp. AP17, we also observed yeast washout after initially increasing the dilution rate to 0.050 h^−1^. Reducing the dilution rate to 0.042 h^−1^ halted yeast washout and resulted in an average biomass production rate of 0.26 ± 0.01 g_biomass_ l^−1^ h^−1^ (**Figure 3c**), which was comparable to that of *Candida* sp. CP14 at the same dilution rate (**Figure 3b-c**). Contrary to *Candida* sp. CP14, a second increase in the dilution rate for *Pichia* sp. AP17 was not feasible, and we observed a recurrence of yeast washout (**Figure 3c**). However, *S. cerevisiae* maintained a stable performance at 0.050 h^−1^, yet its biomass production rate remained relatively low at 0.23 ± 0.01 g_biomass_ l^−1^ h^−1^ compared to the other three yeasts (**Figure 3a-d**). While the dilution rate limits observed in this study align with previously reported thresholds for *S. cerevisiae* [20], it is noteworthy that *C. jadinii* and *Candida* sp. CP14 achieved significantly higher production rates even at equivalent or lower dilution rates (*p* < 0.001 for *C. jadinii*, *p* = 0.031 for *Candida* sp. CP14 relative to *S. cerevisiae*). In contrast, *Pichia* sp. AP17 did not show a statistically significant difference in production rate compared to *S. cerevisiae*.

**Figure 3.**
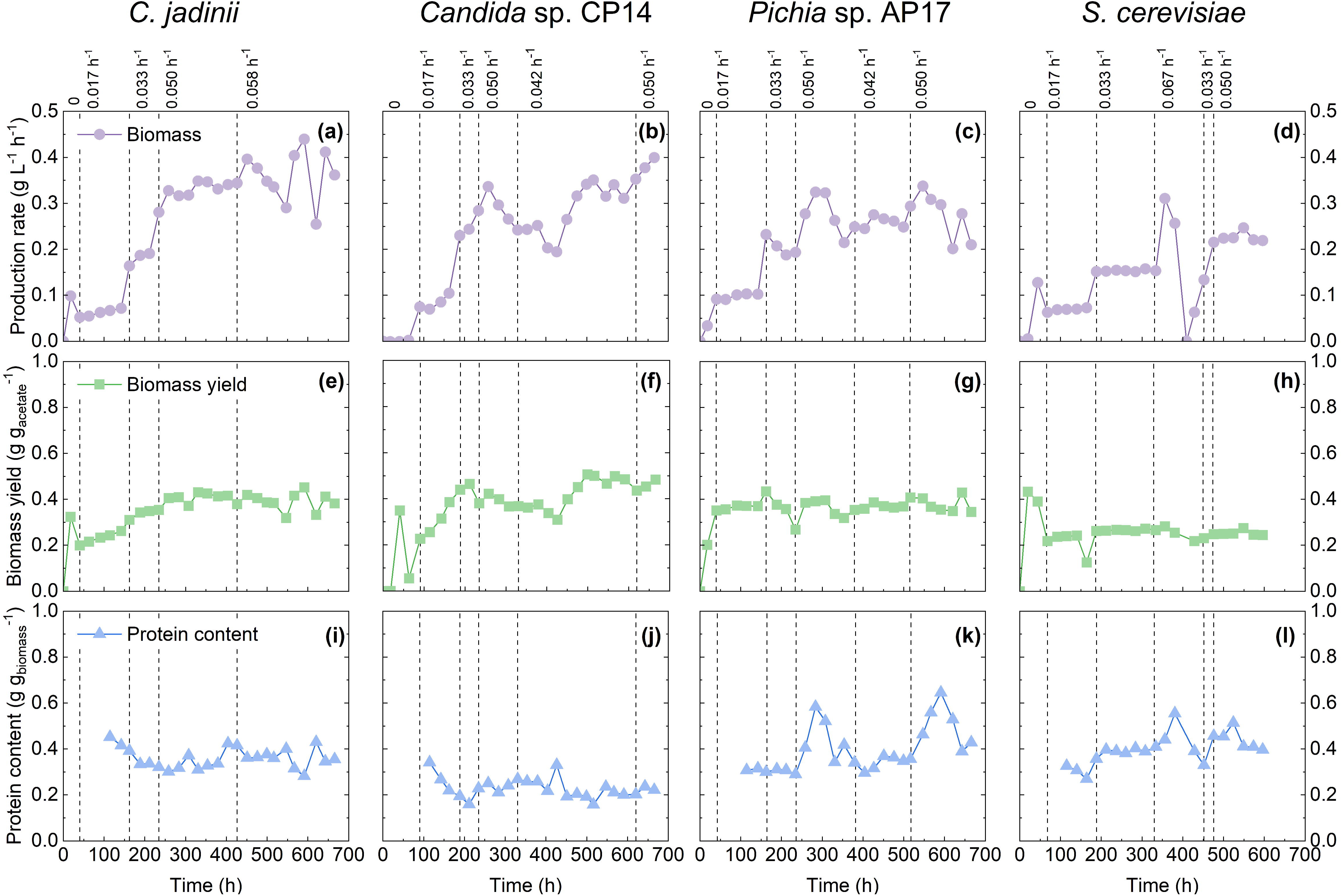
Performance of acetate-grown yeasts in the multi-parallel bioreactor system throughout the operating period of continuous bioreactors. From top to bottom: volumetric biomass production rate (g l^-1^ h^-1^), biomass yield on acetate (g g_acetate_^-1^), and protein content in biomass (g g_biomass_^-1^) of the four yeast strains under continuous culture conditions, and with increasing dilution rates. Vertical dashed lines indicate transitions between operating conditions corresponding to dilution rates. The overall statistical analysis and linear regression results (including slopes, R^2^, and *p*-values) for these trends are provided in Figure S2.

This superior performance of the other non-conventional yeast strains can be attributed to their substantially higher biomass yields than *S. cerevisiae* (**Figure 3e-h**). Both *C. jadinii* and *Candida* sp. CP14 exhibited a gradual increase in biomass yield throughout the operating period of almost 700 h (30 days). At a dilution rate of 0.050 h^−1^, *C. jadinii* achieved an average biomass yield of 0.41 ± 0.03 g g_acetate_^-1^ (**Figure 3e**). Although *Candida* sp. CP14 reached a slightly higher average yield of 0.43 ± 0.07 g_biomass_ g_acetate_^-1^ during the latter stages of operation at a 0.042 h^-1^ dilution rate (**Figure 3f**), this difference between the two strains was not statistically significant. Nevertheless, the biomass yields of both strains were statistically significantly higher than that of *S. cerevisiae* (**Figure 3h**), with both demonstrating highly significant improvements (*p* < 0.001). *Pichia* sp. AP17 and *S. cerevisiae* maintained relatively constant average biomass yields of 0.37 ± 0.01 g_biomass_ g_acetate_^-1^ and 0.25 ± 0.01 g_biomass_ g_acetate_^-1^ throughout the entire operating period, respectively (**Figure 3g and h**), with *Pichia* sp. AP17 also exhibiting a significantly higher yield than *S. cerevisiae* (*p* < 0.001).

The analysis of intracellular protein content for the continuous cultures revealed an opposite trend compared to biomass yield (**Figure 3e-l**). *Candida* sp. CP14 had the lowest protein content among the yeast strains, averaging 0.23 ± 0.05 g_protein_ g_biomass_^-1^ at the end of the operating period at dilution rates of 0.042 and 0.050 h^-1^ (**Figure 3i-l**). This was already observed in our previous continuous culture experiments with the 11 yeast strains, for which the second-fastest-growing strain showed relatively low protein production rates (**Figure 2a**). While the biomass yield of *C. jadinii* and *Candida* sp. CP14 increased throughout the operating period (**Figure 3e-f**), their intracellular protein contents exhibited a slight downward trend (**Figure 3i-j**). Although these negative slopes were not statistically significant (*p* = 0.666 for *C. jadinii* and *p* = 0.148 for *Candida* sp. CP14; **Figure S2** in the supplementary information online), this apparent decline in protein content offset the gains from increased biomass, thereby preventing the overall protein production rates from matching the sharp upward trend observed in their biomass yields. In contrast, the protein content for *Pichia* sp. AP17 and *S. cerevisiae* demonstrated a statistically significant upward trend over the course of the operation (*p* = 0.015 and *p* = 0.011, respectively; **Figure 3k-l** and **Figure S2** in the supplementary information online).

## Some yeast species face a fundamental trade-off between production rate and product quality

The two yeast strains with the highest biomass production rates (*C. jadinii* and *Candida* sp. CP14) showed an increase in biomass yield throughout the operating period (**Figure 3e-f**); however, this was accompanied by a tendency toward lower protein content (**Figure 3i-j**; not statistically significant over time, **Figure S2**), and protein content correlated negatively with biomass production rate (**Figure 4a-b**). In contrast, the two yeast strains with the lowest biomass production rates out of the four with steady biomass yields (*Pichia* sp. AP17 and *S. cerevisiae*) showed a slight upward trend in the protein content, which was statistically significant, with an average 0.40 ± 0.102 and 0.40 ± 0.065 g_protein_ g_biomass_^-1^ throughout the entire operating period, respectively (**Figure 3k-l**). We also tested the correlation between the volumetric biomass production rate and protein content throughout the entire operating period for the four yeast strains in continuous culture. The two fastest-growing yeast strains (*C. jadinii* and *Candida* sp. CP14) revealed a negative correlation (**Figure 4a-b**), while this was the opposite for the two slowest-growing strains (*Pichia* sp. AP17 and *S. cerevisiae*) (**Figure 4c-d**). Thus, faster growth may lead to either lower or higher protein content depending on the yeast strain (**Figure 4a-d**). For *S. cerevisiae* as the benchmark strain, the positive slope between the volumetric biomass production rate and protein content (0.73 ± 0.147 g_protein_ l h g_biomass_^-2^ in **Figure 4d**) indicates that accelerating growth carries the distinct advantage of simultaneously elevating cellular protein density. This explains, for the above-described 11-yeast strain comparison in continuous bioreactor systems, why *C. jadinii* achieved a 43% higher volumetric biomass production rate than *S. cerevisiae* in continuous cultures, while its volumetric protein production rate increased by only 10% (**Figure 2a**). In addition, the elevated protein content observed during the highest biomass growth rate for *S. cerevisiae* on acetate at a dilution rate of 0.05 h^-1^ at the end of the operating period was further corroborated by the amino acid profiles. Quantitative analysis revealed that the essential amino acid (EAA) content of *S. cerevisiae* was 1.1 to 1.4 times higher than that of the other tested yeast strains (**Figure 5**). For this analysis, biomass samples were collected during the stable steady-state periods of each continuous culture, specifically between 620 h and 700 h of operation for *C. jadinii*, *Candida* sp. CP14, and *Pichia* sp. AP17, and between 330 h and 410 h for *S. cerevisiae*. Specifically, *S. cerevisiae* exhibited the highest cumulative EAA concentration at 182.5 ± 26.9 mg_EAA_ g_biomass_^-1^, followed by *Pichia* sp. AP17 (166.1 ± 16.2 mg_EAA_ g_biomass_^-1^), *C. jadinii* (164.9 ± 21.9 mg_EAA_ g_biomass_^-1^), and *Candida* sp. CP14 (134.2 ± 18.4 mg_EAA_ g_biomass_^-1^).

**Figure 4.**
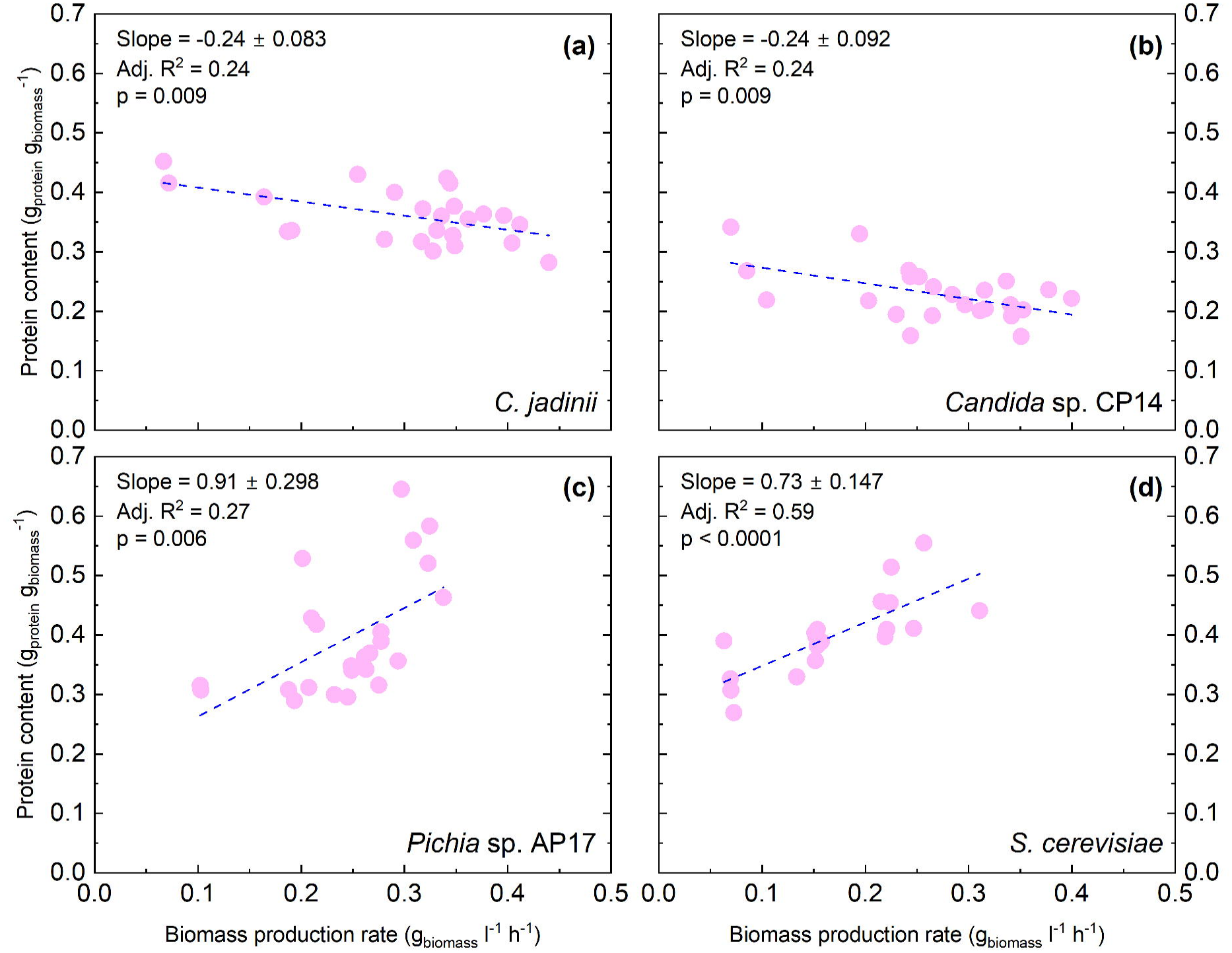
Correlation between protein content (g_protein_ g_biomass_^-1^) and biomass production rate (g_biomass_ l^-1^ h^-1^) for four yeast strains that were grown on acetate under continuous conditions. Dashed lines represent the best-fit linear regressions. The correlation trends were derived from all available data points collected throughout the entire cultivation period (encompassing both transient and steady-state phases).

**Figure 5.**
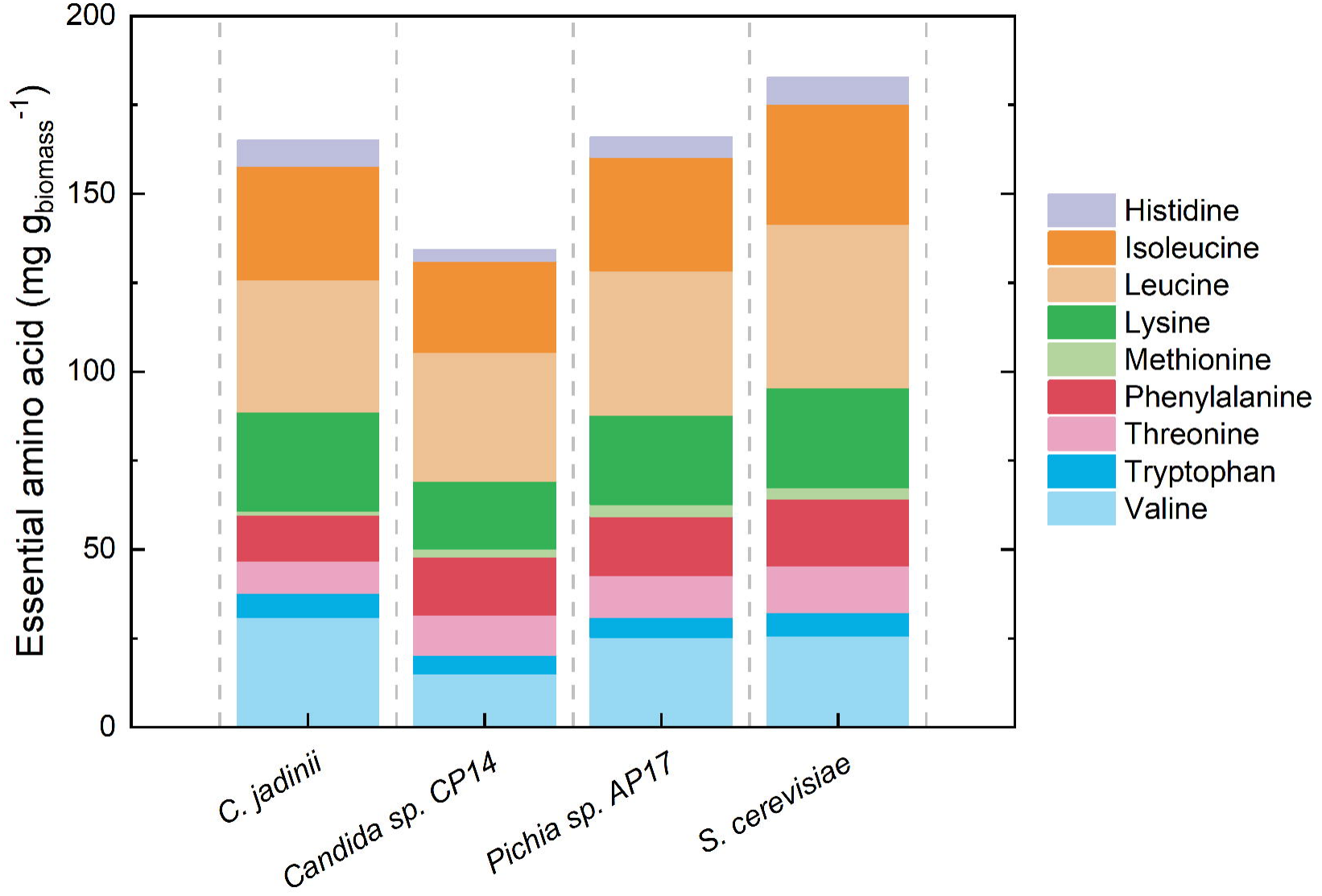
Essential amino acid composition of the biomass (mg g_biomass_^-1^) from the indicated yeasts grown on acetate under continuous growth conditions. Values represent the mean of four samples collected during steady state from a single reactor for each strain (3 for *Pichia* sp. AP17; One *Pichia* sp. AP17 sample, with a signal of about 1% of the other samples, was excluded). Samples were collected between 620 h and 700 h of cultivation for *C. jadinii*, *Candida* sp. CP14, and *Pichia* sp. AP17, and between 330 h and 410 h for *S. cerevisiae*. (Error bars for individual amino acids are omitted for clarity; individual standard deviations and comprehensive statistical analyses are provided in Supplementary Table S2).

The observed negative correlation between volumetric biomass production rate and protein content for the faster-growing *C. jadinii* and *Candida* sp. CP14 strains align with the rate-*versus*-product-quality trade-off, which was described by Sakarika *et al.* [40]. These authors observed that protein content varied between growth phases. According to this trade-off, during the stationary phase, cells produce protective proteins to support survival, increasing the protein content, whereas during the exponential phase, cells are smaller and less protein-dense, decreasing the protein content. Further mechanistic insights from Vieira-Lara *et al.* help explain this physiological shift in *C. jadinii* [41]. In ethanol- and non-fermentable-substrate-grown cultures, quantitative proteomic and biomass analyses demonstrated that higher growth rates drive a substantial reallocation of cellular resources toward rapid biomass accumulation rather than maintaining high protein density [41]. Under such accelerated growth, cellular metabolism prioritizes the accumulation of non-protein storage components, including structural carbohydrates and lipids, relative to total protein synthesis [40, 41]. This macromolecular reallocation explains why a substantial increase in the volumetric biomass production rate yielded only a marginal gain in the protein production rate in fast-growing strains, such as *C. jadinii*, as the carbon flux from acetate was primarily diverted toward quantitative biomass expansion rather than maximizing the cellular protein fraction.

## Discussion

### Biomass yields are connected to energy consumption

The two-stage power-to-protein system converts electrical power into microbial protein *via* an electrolysis step, an autotrophic first stage, and a heterotrophic second stage. The most sensitive parameter in the techno-economic analysis of this system is the energy transfer efficiency of the yeast strains in the second stage [42]. This makes sense because the high energy cost of generating H_2_, which is required for acetate production, should not be wasted on inefficient yeast growth. To quantify how efficiently metabolic energy is conserved during aerobic growth on acetate, we applied McCarty’s thermodynamic electron-equivalents model [21, 22] using the experimentally determined biomass yields (*Y*, mol_biomass_ mol_acetate_^-1^; empirical biomass formula C_5_H_7_O_2_N) (**Table 2**). Stoichiometrically, a higher conversion of substrate into biomass decreases the stoichiometric oxygen coefficient ( *n*), reflecting reduced heat dissipation. Through this thermodynamic balance, the empirical energy transfer efficiency (*ε*) was determined to be substantially higher for *C. jadinii* (*ε* = 0.47) and *Candida* sp. CP14 (*ε* = 0.50) compared to *S. cerevisiae* (*ε* = 0.31) (**Table 2**).

**Table 2.** Comparison of the different acetate-grown yeasts in terms of their biomass yield.

|  | *C. jadinii* | *Candida* sp. CP14 | *Pichia* sp. AP17 | *S. cerevisiae* | *S. cerevisiae* (calculated) |
|---|---|---|---|---|---|
| Biomass yield (g<sub>biomass</sub> g<sub>acetate</sub><sup>-1</sup>) | 0.41 | 0.43 | 0.37 | 0.25 | NA |
| Biomass yield (*Y*, mol<sub>biomass</sub> mol<sub>acetate</sub><sup>-1</sup>)<sup>a</sup> | 0.21 | 0.22 | 0.19 | 0.13 | 0.26 |
| O<sub>2</sub> and CO<sub>2</sub> Coeff. (*n*)<sup>b</sup> | 0.94 | 0.90 | 1.05 | 1.34 | 0.72 |
| H<sub>2</sub>O Coeff. (*m*)<sup>b</sup> | 1.57 | 1.56 | 1.62 | 1.74 | 1.49 |
| Energy transfer efficiency (ε)<sup>c</sup> | 0.47 | 0.50 | 0.43 | 0.31 | 0.60 |
| Biomass yield per energy input (mg kJ<sup>-1</sup>)<sup>d</sup> | 20.39 | 20.96 | 18.10 | 12.54 | 24.36 |
| Reference | This study | This study | This study | This study | [16] |

<sup>a</sup> Biomass (empirically estimated as C<sub>5</sub>H<sub>7</sub>O<sub>2</sub>N) yield on acetate (mol<sub>biomass</sub> mol<sub>acetate</sub><sup>-1</sup>) [21, 22].
<sup>b</sup> Stoichiometric coefficients based on the general equation:
*CH<sub>3</sub>COO<sup>−</sup> + H<sup>+</sup> + n · O<sub>2</sub> + Y · NH<sub>3</sub> → Y · C<sub>5</sub>H<sub>7</sub>O<sub>2</sub>N + n · CO<sub>2</sub> + m · H<sub>2</sub>O*
<sup>c</sup> Energy transfer efficiency, defined as the conserved energy in the electron-transfer reaction, was calculated using the thermodynamic electron-equivalents model [21, 22].
<sup>d</sup> The amount of energy input into the electrolyzer was estimated with an 80% energy efficiency: 148.238 kJ e<sup>-</sup><sub>eq</sub><sup>-1</sup>

Mishra *et al*. previously calculated a theoretical biomass yield per unit of energy of 24.36 mg_biomass_ kJ^-1^ for the two-stage power-to-protein system with heterotrophic growth on acetate in the second stage, assuming an energy transfer efficiency of 0.60 [16]. However, we found that the experimental biomass yield of *S. cerevisiae* on acetate was only approximately 0.13 mol_biomass_ mol_acetate_^-1^, resulting in a relatively low energy transfer efficiency of 0.31 (**Table 2**). Consequently, the biomass yield per unit of energy would be only 12.54 mg_biomass_ kJ^-1^ (**Table 2**), indicating the importance of empirically estimating the energy transfer efficiency. In contrast, *Candida* sp. CP14 achieved an energy transfer efficiency of 0.50 (**Table 2**). This corresponds to a biomass yield per unit of energy input of 20.96 mg_biomass_ kJ^−1^, which is considerably closer to the value of 24.36 mg_biomass_ kJ^-1^ that was calculated by Mishra et al. [16]. *C. jadinii* performed similarly with an energy transfer efficiency of 0.47 and a biomass yield per unit of energy input of 20.39 mg_biomass_ kJ^−1^ (**Table 2**). Thus, when only the most sensitive parameter of the system’s economic viability is considered, both *Candida* sp. CP14 and *C. jadinii* may be superior candidates compared to *Pichia* sp. AP17 and *S. cerevisiae*. However, volumetric biomass and protein production rates will also be important for the economic viability, and here *C. jadinii* emerged as the more promising strain compared to *Candida* sp. CP14, because the volumetric production rates and the protein content were all superior throughout the operating period under continuous conditions (**Figure 3a-b and i-j**).

To understand the metabolic basis for the superior biomass yield and thermodynamic efficiency of *C. jadinii* over *S. cerevisiae*, the underlying bioenergetics of acetate catabolism must be considered. The metabolic conversion of acetate to CO_2_ yields reduced cofactors (3 NAD(P)H and 1 FADH_2_), but results in a net deficit of one ATP equivalent at the substrate level. Specifically, the activation of acetate to acetyl-CoA by AMP-forming acetyl-CoA synthetase consumes two ATP equivalents (ATP → AMP + PP*_i_*) [43], which is only partially offset by the generation of 1 ATP within the TCA cycle. Consequently, the net ATP yield from acetate catabolism is determined entirely by the efficiency of oxidative phosphorylation during NADH and FADH_2_ reoxidation through the mitochondrial respiratory chain. This critical reliance on respiration highlights why respiratory energy coupling, quantitatively expressed by the P/O ratio, is the primary driver of strain performance. A critical determinant of this ratio is the presence of Complex I (*i.e.*, a multi-subunit, proton-pumping NADH dehydrogenase), which facilitates the establishment of a proton gradient across the inner mitochondrial membrane [25, 44]. Notably, many prominent industrial yeast species, including *S. cerevisiae* and *K. lactis*, lack the genetic architecture for Complex I and instead utilize single-subunit, non-proton-translocating NADH dehydrogenases [45, 46]. In contrast, *C. jadinii* possesses the genes for both Complex I and its non-proton-translocating counterparts [47]. The overall respiratory efficiency in *C. jadinii* is, therefore, governed by regulatory mechanisms that modulate NADH oxidation between these two distinct respiratory branches along a rate-yield trade-off [41, 47]. While non-proton-translocating dehydrogenases facilitate rapid growth kinetics, Complex I engagement optimizes the P/O ratio and substrate conversion yield [25]. This metabolic plasticity offers critical operational advantages, as cultivation parameters (*e.g.*, dilution rate or substrate feeding) can be adjusted to balance rapid biomass buildup with high thermodynamic energy conservation. This dual capability suggests that *C. jadinii* is well-suited for high-yield power-to-protein processes.

## The choice of yeast strain affects the nutritional properties of microbial protein

Based on the joint collaboration by the Food and Agriculture Organization (FAO), World Health Organization (WHO), and United Nations University (UNU), safe protein intake is 0.83 g_protein_ kg_weight_⁻¹ day⁻¹ [48]. For a 62-kg adult, the global average body weight [49], this corresponds to 51.5 g protein per day, which would be supplied by approximately 152 g of *C. jadinii* dry biomass at the measured protein content of 0.34 g_protein_ g_biomass_^-1^ (**Table S1**). This is less than the amount of conventional protein foods required to supply the same protein, such as firm tofu (298 g), ground beef (200 g), or even chicken breast (166 g) [50–52] (all as eaten, including water; *C. jadinii* as dry biomass).

*C. jadinii* not only surpassed the volumetric biomass growth rate and biomass yields but also demonstrated a considerably higher biomass yield on acetate than *S. cerevisiae*. However, the concentration of the essential amino acids was slightly higher for *S. cerevisiae* than for *C. jadinii* (182.5 vs. 164.9 mg_EAA_ g_biomass_⁻¹; **Figure 5**). Although *S. cerevisiae* had a slightly higher total essential amino acid content, *C. jadinii* combined the highest biomass production rate and a high biomass yield with a comparable total essential amino acid content, showing that strain choice affects nutritional quality independently of production kinetics. Methionine was the most limiting essential amino acid in all four strains (**Table S2**), consistent with reports for other *C. jadinii* preparations [53] and for single-cell protein more broadly. For *C. jadinii*, the measured methionine content of 1.3 mg g_biomass_^-1^ would supply only 0.2 g of methionine at 152 g day^-1^, which is 21% of the 930 mg day^-1^ requirement for sulfur-containing amino acids (methionine plus cysteine) of a 62-kg adult [48]. Because cysteine was not detected with our digestion method, we could not determine the combined requirement. If cysteine contributed nothing, covering the requirement with methionine alone would take about 715 g of dry biomass per day, which is therefore an upper bound. The corresponding values for the other strains were about 390 g (*Candida* sp. CP14), 270 g (*Pichia* sp. AP17), and 300 g (*S. cerevisiae*). Thus, *C. jadinii* biomass is better viewed as a protein supplement to be combined with methionine-rich protein sources than as a sole protein source, and amino acid analysis that includes cysteine, with an oxidative hydrolysis step, would be needed to refine these numbers.

A further constraint on the use of yeast biomass as human food is its nucleic acid content, which we did not measure. Fungal biomass, including yeast, is expected to contain 7-10% nucleic acids [54], and 6.8% has been reported for *C. jadinii* in fed-batch cultures, within a range of 4.0-10.2% for yeasts [7]. Purines derived from RNA breakdown increase uric acid concentrations in blood plasma and can cause gout and kidney stones, which makes this nucleic acid content too high for human consumption without processing [55, 56]. Food-grade yeast protein has been suggested to require a reduction to 2-3% of the dry weight or less [7]. At 6.8%, 152 g of dry biomass would contain about 10 g of nucleic acids, so that roughly 56-71% of them would have to be removed to reach 2-3%. Treatments of fungal biomass can reduce the RNA content to below 2%, for example, by heat activation of endogenous ribonucleases at 60-70 °C, as applied for Quorn®, or by alkaline treatment, but ribonuclease treatments have been reported to lose 30-38% of the biomass [54]. Such a loss would lower the biomass yield per energy input (Table 2) by roughly a third, for all yeasts alike. The nucleic acid content of acetate-grown *C. jadinii*, and the efficiency and biomass loss of removal treatments for this yeast, therefore, remain to be determined.

This study successfully screened and evaluated high-efficiency acetate-assimilating yeast strains within a two-stage power-to-protein system, demonstrating their potential as sustainable alternatives for microbial protein production. The findings highlight that non-conventional yeast species offer considerable metabolic advantages over the traditional model yeast, *S. cerevisiae*. *C. jadinii* emerged as a superior candidate, achieving higher biomass production rates and substrate conversion yields compared to *S. cerevisiae* in continuous bioreactor experiments. *C. jadinii* exhibited superior energy transfer efficiency and lower oxygen demand, which is pertinent for the economic viability of the system. However, a negative correlation between biomass production rate and protein content was observed in *C. jadinii*. As growth rates increase, metabolic resources are diverted toward quantitative biomass expansion, such as carbohydrates and lipids, rather than maintaining high protein density. Despite variations in protein density, *C. jadinii* remained a protein-rich biomass. Approximately 152 g of *C. jadinii* dry biomass per day would meet the WHO/FAO/UNU safe protein intake for a 62-kg adult on a total-protein basis; however, the sulfur amino acid content, which we could not fully quantify, and the expected high nucleic acid content would need to be addressed before use as a sole protein source.

Further development of this platform will require work beyond the laboratory scale. The strain-optimized process described here is at an experimental proof-of-concept stage, and its transition to pilot-plant trials depends on three issues that we did not address here. First, oxygen transfer rates must be optimized to prevent washout and to unlock higher volumetric protein productivities at elevated dilution rates. Second, the genetic and metabolic stability of *C. jadinii* must be verified during prolonged continuous cultivation. Third, this aerobic stage must be integrated with the autotrophic CO2-to-acetate stage, so that performance can be assessed on real effluents, including fluctuations in substrate supply and medium composition.

## Limitations of the study

Several limitations should be considered when interpreting these results. First, protein content was quantified colorimetrically by the Lowry method against a bovine serum albumin standard rather than from total nitrogen, so the absolute protein contents reported here are method-dependent and are not directly comparable with crude-protein values obtained by nitrogen determination. Second, the amino acid analysis relied on enzymatic digestion with Protease XIV rather than acid hydrolysis with performic acid oxidation, and cysteine was therefore not recovered; the sulfur amino acid content, and consequently the biomass requirement calculated from it, should be regarded as a conservative upper bound. Third, each strain was cultivated in a single bioreactor, so the replicates reported here are repeated measurements within one continuous culture rather than independent biological replicates across cultures, and between-strain differences should be interpreted accordingly. Fourth, the environmental isolates were identified using the internal transcribed spacer region alone and are, therefore, assigned at the genus level; species-level assignment would require additional markers. Finally, the nucleic acid content of the biomass was not measured in this study, and the constraint discussed above is based on published values for this species.

## RESOURCE AVAILABILITY

### Lead contact

Further information and requests for resources and materials should be directed to and will be fulfilled by the Lead Contact, Largus T. Angenent.

### Materials availability

The six yeast isolates generated in this study (*Candida* sp. CP14, *Pichia* sp. AP17, *Pichia* sp. AP2, *Yarrowia* sp. KA1, *Geotrichum* sp. PF1, and *Cyberlindnera* sp. FK) are available from the lead contact upon request.

### Data and code availability

The ITS sequences of the six yeast isolates have been deposited in GenBank under accession numbers QB131458–QB131463 and are publicly available as of the date of publication. Accession numbers are also listed in the key resources table. All datasets are available in the manuscript or supplemental information. The paper does not report original code. Any additional information required to reanalyze the data reported in this paper is available from the lead contact upon request.

## Acknowledgments

1. L. T. A. acknowledges the support from the Henriette Herz Scouting Programme of the Alexander von Humboldt Foundation, and H. K. acknowledges a postdoctoral fellowship from the Alexander von Humboldt Foundation. The authors acknowledge support from: (1) the Alexander von Humboldt Foundation in the framework of the Alexander von Humboldt Professorship that is endowed by the Federal Ministry of Education and Research in Germany; (2) the Novo Nordisk Foundation CO_2_ Research Center (CORC) funded by the Novo Nordisk Foundation with grant number NNF21SA0072700; (3) the Novo Nordisk Foundation within the Acetate Consortium project (grant agreement number NNF23SA0083722); and (4) the Leibniz prize from the German research foundation (DFG) (all to L. T. A.). D.M. acknowledges the support of Dr. Dai Long Vu regarding the mass spectrometry method application. Graphical abstract created with BioRender.com.

## Author contributions

Conceptualization: H.K. and L.T.A; data curation: H.K.; formal analysis: H.K.; funding acquisition: H.K., L.M.S., and L.T.A.; investigation methodology and validation: H.K., L.M.S., and D.M.; project administration: H.K.; resources: L.T.A. and L.M.S.; supervision: L.M.S., A.M.S, and L.T.A.; visualization: H.K.; writing – original draft: H.K. and L.T.A.; writing – review and editing: H.K., L.M.S., A.M.S, D.M., and L.T.A.

## Declaration of generative AI and AI-assisted technologies in the writing process

During manuscript preparation and after completing the writing, the authors used Claude Research (Anthropic) to improve the language of the text. After using this tool, the authors reviewed and edited the content as needed and take full responsibility for the published article.

## Supplemental information

Supplemental information to this article can be found online at [DOI].

### STAR★METHODS

**KEY RESOURCE TABLE**

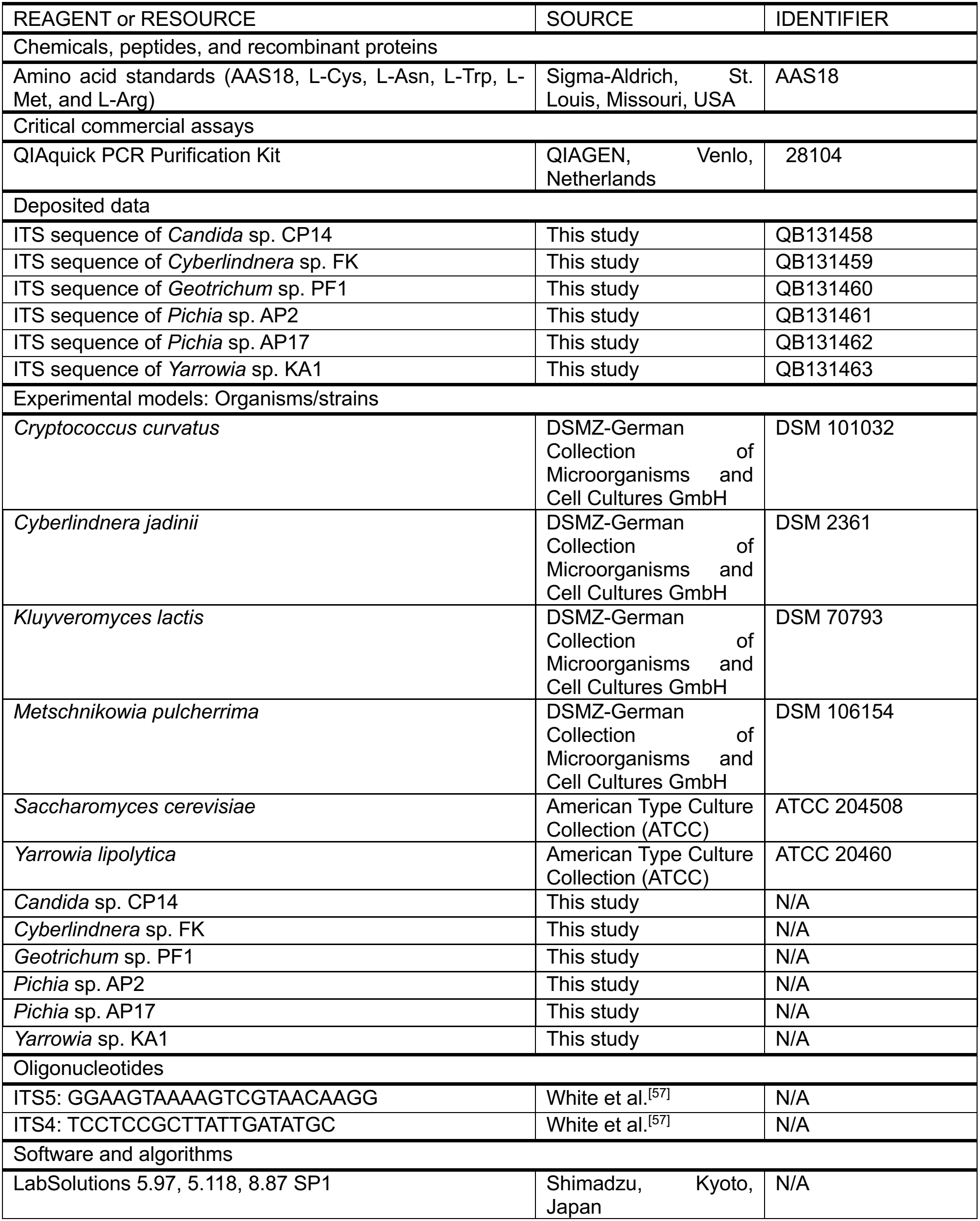
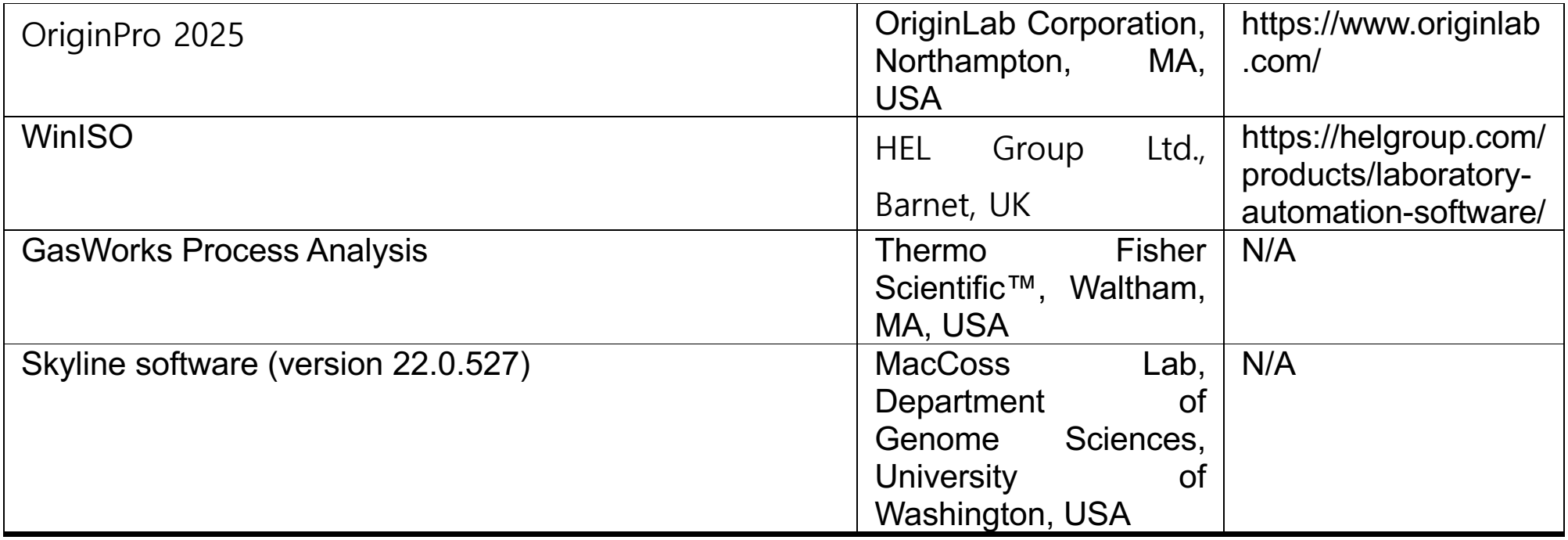

### EXPERIMENTAL MODEL AND STUDY PARTICIPANT DETAILS

#### Microbial strains

*Saccharomyces cerevisiae* S288C (ATCC 204508) and *Yarrowia lipolytica* (ATCC 20460) were obtained from ATCC (Manassas, VA, USA). *Cryptococcus curvatus* (DSM 101032), *Cyberlindnera jadinii* (DSM 2361), *Kluyveromyces lactis* (DSM 70793), and *Metschnikowia pulcherrima* (DSM 106154) were obtained from the DSMZ (Braunschweig, Germany).

#### Growth medium composition

The medium for yeast isolation, flask experiments, and bioreactor operations was prepared as follows:

#### Yeast nitrogenous base medium (YNB)

YNB mineral salts: (NH_4_)2SO_4_ (5 g l^−1^), KH_2_PO_4_ (1 g l^−1^), MgSO_4_ x 7H_2_O (0.5 g l^−1^), NaCl (0.1 g l^−1^), and CaCl_2_ (0.1 g l^−1^)

YNB trace element solution (100x): H_3_BO_3_ (50 mg l^−1^), CuSO_4_ x 5H_2_O (4 mg l^−1^), KI (10 mg l^−1^), FeCl_3_ x 6 H_2_O (20 mg l^−1^), MnSO_4_ (40 mg l^−1^), Na_2_MoO_4_ x 2H_2_O (20 mg l^−1^), and ZnSO_4_ x 7H_2_O (40 mg l^-1^)

YNB vitamin solution (100x): folic acid (0.2 mg l^-1^), myo-inositol (200 mg l^−1^), thiamine HCl (40 mg l^-1^), pyridoxine HCl (40 mg l^-1^), D-pantothenic acid hemicalcium salt (40 mg l^-1^), biotin (0.2 mg l^-1^), riboflavin (20 mg l^-1^), aminobenzoic acid (20 mg l^-1^), and nicotinic acid (40 mg l^-1^)

YNB acetate liquid medium (YNBA) was prepared by adding 150 mM sodium acetate to YNB as the sole carbon source. YNB citrate liquid medium (YNBC) was similarly prepared with 150 mM sodium citrate as the sole carbon source. Solid media for acetate and citrate (YNBAS and YNBCS, respectively) were prepared by supplementing YNBA and YNBC with 1.5% (w/v) agar. These solid media were used to isolate yeasts capable of utilizing acetate or citrate as the sole carbon source.

#### Cultivation conditions

All yeast strains were pre-cultured in 50 ml of yeast peptone dextrose (YPD) medium [yeast extract (10 g l⁻¹), peptone (20 g l⁻¹), glucose (20 g l⁻¹)] from frozen stocks. The pre-cultivation was carried out at 30°C with agitation at 150 rpm for approximately 16 h. For flask experiments, 50 ml of yeast nitrogen base (YNB) medium was used in 300-ml baffled Erlenmeyer flasks. The YNB medium per liter contained (NH₄)₂SO₄ (5 g), KH₂PO₄ (1 g), MgSO₄ × 7H₂O (0.5 g), NaCl (0.1 g), CaCl₂ (0.1 g), 10 ml trace elements (100×), and 10 ml vitamins (100×) (see growth medium composition). Sodium acetate (150 mM, 99.7% purity) was used as the substrate, and MES (19.52 g l⁻¹) was added as a buffering agent only in the flask experiments. The flasks were inoculated with pre-cultures grown in YPD to a starting OD₆₀₀ of 0.05. Cultivation was conducted at 30°C with shaking at 150 rpm for 72 h. During the cultivation period, daily samples were taken to measure OD₆₀₀, pH, and acetate concentrations.

## METHOD DETAILS

### Isolation of yeasts

A series of isolation experiments was conducted using various environmental and industrial samples. In total, ten samples were screened, including fruit surfaces, fermentation residues, and mixed microbial communities. Among these, three samples yielded isolates with notable acetate-assimilating capabilities: fresh peaches obtained from a local supermarket, a bioreactor sample provided by Gemeinhardt *et al.* [58], and homemade kimchi. Each sample (25 g) was placed in a separate 500-mL Erlenmeyer flask containing 225 mL of sterile saline. The flasks were shaken at 150 rpm for 20 min at 30 °C using an incubator shaker. From each resulting suspension, a 5-mL aliquot was transferred to 100 ml of YPD broth supplemented with 2 ml of streptomycin solution (1 g l⁻¹) to eliminate bacteria. The cultures were incubated at 30°C with shaking at 150 rpm for 24 h to enrich the yeast populations. After enrichment, serial dilutions were prepared using sterile saline. The diluted suspensions were spread onto YNBAS and YNBCS plates and incubated at 30 °C for 24 h. Colonies exhibiting typical yeast-like morphology were selected and sub-cultured to obtain pure isolates.

### Yeast Identification

The isolated yeasts were identified through polymerase chain reaction (PCR) amplification of the internal transcribed spacer (ITS) region of nuclear DNA (nrDNA), which is a commonly used DNA barcoding marker for genus-level identification, followed by Sanger sequencing. PCR was performed using the forward primer ITS5 (5′-GGAAGTAAAAGTCGTAACAAGG-3′) and reverse primer ITS4 (5′-TCCTCCGCTTATTGATATGC-3′) [57]. PCR products were analyzed *via* gel electrophoresis, and the amplified fragments were purified using the QIAquick PCR Purification Kit (QIAGEN, Venlo, Netherlands). The purified PCR products were submitted to GENEWIZ (Leipzig, Germany) for sequencing. The obtained sequences were compared against those in the GenBank database using the BLAST search tool to identify the genus of the strains. The ITS sequences were deposited in GenBank (accession numbers QB131458–QB131463).

### Multi-parallel bioreactor system

Yeast cultivations were carried out using a BioXplorer miniature stirred-tank bioreactor system (HEL Group Ltd., Barnet, UK), comprising eight independently controllable 150-ml glass reactors. All reactors were positioned within a common heating block, which enabled individual control of temperature and agitation. Each vessel was equipped with electrochemical probes for monitoring pH, oxidation-reduction potential (ORP), and temperature, managed via WinISO software (HEL Group Ltd., Barnet, UK). Three peristaltic pumps were connected to each reactor to independently deliver acid for pH regulation, introduce feed medium (2× YNBA), and remove effluent.

The bioreactor vessels were autoclaved, containing 120 ml of distilled H2O, along with the associated tubing. After sterilization, the water was removed aseptically inside a clean bench, and each vessel was subsequently filled with 120 ml of pre-sterilized YNBA medium. Antifoam (Antifoam 204) was added to the medium at a final concentration of 10 μl l⁻¹. The system was continuously aerated with compressed air at a flow rate of 20 ml min⁻¹.

Each reactor was inoculated with yeast preculture grown in YPD medium to achieve an initial optical density (OD₆₀₀) of 0.05. Cultivations were conducted at 30°C with agitation at approximately 500 rpm. The pH was maintained at 5.5 through automatic addition of 3 M phosphoric acid. No buffering agents were added to the medium. Once exponential growth was observed, continuous operation was initiated by feeding 2× concentrated sterile YNBA medium with 250 mM of sodium acetate. The dilution rate was adjusted between 0.017 and 0.067 h⁻¹, depending on the experimental conditions. Biomass was continuously collected in 2-l sterile glass bottles connected to each reactor’s effluent outlet.

### Biomass and HPLC measurements

Samples from each reactor were collected daily to analyze growth (OD₆₀₀) and substrate consumption (HPLC). Biomass concentration during both batch and continuous cultivation was monitored by measuring optical density at 600 nm using a BioMate™ 160 UV-Vis spectrophotometer (Thermo Fisher Scientific™, Waltham, MA, USA). Cell dry weight (CDW) was estimated using correlation factors established in this study. To check for contamination, daily samples from both cultivation stages were observed under a phase-contrast microscope (Olympus BX41, Olympus, Tokyo, Japan). Additionally, the pH of each reactor was measured daily using an external pH meter (VWR pHenomenal® pH 1100L, Radnor, PA, USA). Acetate concentrations were determined by high-performance liquid chromatography (HPLC) using an LC20 system (Shimadzu, Kyoto, Japan) equipped with an Aminex HPX-87H column (Bio-Rad, Hercules, CA, USA) as the stationary phase. The mobile phase consisted of 5 mM sulfuric acid, and the method was run isocratically for 31 min with an injection volume of 20 μl. In this study, the term acetate refers to a pH-dependent mixture of acetate and acetic acid.

### Gas analysis

The off-gas from all eight reactors was analyzed daily using a gas mass spectrometer (Prima BT, Thermo Fisher Scientific™, Waltham, MA, USA). The Prima BT is equipped with a small flow cell that enables continuous analysis across various mass-to-charge (m/z) ratios. For our configuration, each channel underwent 10 s of stream flushing followed by 8 s of measurement (2 s per m/z value: 28, 32, 40, 44). These settings allowed for the monitoring of nitrogen (N₂), oxygen (O₂), argon (Ar), and carbon dioxide (CO₂) concentrations in the off-gas.

### Protein determination

For protein quantification, 1-ml samples were collected and centrifuged at 13,000 rpm. The resulting pellets were washed with 1 ml of double-distilled water (ddH₂O) and resuspended in 1 ml of 1 M NaOH. Samples were stored at –20°C until further analysis. Protein concentrations were determined using the Lowry method [59]. The Lowry method is based on the Biuret reaction (interaction of cupric ions with peptide bonds under alkaline conditions) and subsequent oxidation of aromatic amino acids. For the Lowry assay, samples and bovine serum albumin (BSA) standards (0, 112.5, 225, 450, 675, 900, 1125, and 1350 μg ml⁻¹) were heated in a block at 100°C for 10 min, then immediately cooled on ice. Samples were diluted if necessary. A 10 μl aliquot of each standard or sample was transferred to a 96-well plate, followed by the addition of 200 μl of reagent A [Na₂CO₃ (0.2 M), NaOH (0.1 M), CuSO₄ (0.6 mM), and NaK-tartrate (0.7 mM)]. Absorbance was first measured at 750 nm to obtain blank values. Then, 20 μl of reagent B (1 M Folin–Ciocalteu’s phenol reagent) was added to each well. The plate was incubated in the dark at room temperature for 15 min and measured again at 750 nm. Protein concentrations were calculated by subtracting the blank values and referencing the BSA standard curve.

### Amino acid analysis

To analyze amino acid composition, 10 ml samples were harvested from each reactor and centrifuged at 3,450g (3,000 rpm) for 10 min using a swing-out rotor. The resulting cell pellets were washed with 10 ml of double-distilled water (ddH₂O), then recentrifuged under identical conditions. After being lyophilized (Beta 1-8 LSCplus, Christ, Germany), 2.5 mg of the dried biomass was resuspended in 0.1 ml of 0.1 M Tris-buffer (pH 5.0). Cell disruption was performed *via* sonication (Branson Sonifier 450, Missouri, USA) at intensity 8 and a 40% duty cycle, consisting of eight 30-s bursts on ice. Subsequently, Protease XIV was introduced at an enzyme-to-sample ratio of 5:95 (w/w), and the mixture was incubated at 37°C for 48 h. After digestion, the samples were centrifuged, and 1 ml of the supernatant was collected into autosampler vials for HPLC-MS/MS analysis. Amino acid standards (AAS18, L-Cys, L-Asn, L-Trp, L-Met, and L-Arg) and ammonium formate were sourced from Sigma-Aldrich (St. Louis, Missouri, USA), while LC-MS grade solvents (water, acetonitrile, and formic acid) were obtained from Thermo Fisher Scientific (Waltham, Massachusetts, USA) and VWR International (Radnor, Pennsylvania, USA). The analysis was conducted using a Vanquish™ HPLC system coupled with a TSQ-Altis Triple Quadrupole Mass Spectrometer equipped with a heated electrospray ionization (HESI) probe (Thermo Fisher Scientific, Waltham, Massachusetts, USA). Chromatographic separation was performed on an Imtakt Intrada amino acid column (50 × 3 mm, 3 μm, Kyoto, Japan) at 35°C, with a flow rate of 0.4 mL/min and an injection volume of 5 μl. The mobile phase consisted of (A) 100 mM ammonium formate in water and (B) acetonitrile/water/formic acid (95:5:0.3, v/v/v), following a gradient method adapted from Liu *et al.* [60]. Mass spectrometry was operated in positive ion mode using Selected Reaction Monitoring (SRM), with fragmentation and collision energies optimized via syringe infusion. Nitrogen served as the sheath, sweep, and auxiliary gas, while Argon was employed as the collision-induced dissociation (CID) gas at 1.5 mTorr. Key ESI source parameters included an ion spray voltage of 3,500 V, an ion transfer tube temperature of 325°C, and a vaporizer temperature of 350°C. Data acquisition and system control were managed through Xcalibur™ and TSQ Altis Plus Tune software (version 3.4, Thermo Fisher Scientific, Waltham, Massachusetts, USA). Finally, peak integration and data inspection were performed using Skyline software (version 22.0.527, Mac Coss Lab, Department of Genome Sciences, University of Washington, USA).

### Reaction stoichiometries of the microbes

Energy transfer efficiency, defined as the conserved energy in the electron-transfer reaction, was calculated using the thermodynamic electron-equivalents model. The biochemical reactions involved in biomass production are modeled using the thermodynamic electron equivalents framework [21, 22]. The energy requirement for cell synthesis (A) was determined using **Equation 1**.

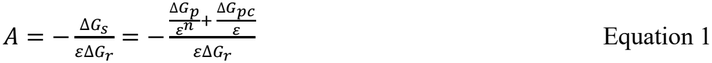

with ΔG_s_ representing the energy required to synthesize one equivalent of cells; ΔG_r_ = ΔG^0^_a_^’^ -ΔG^0^_d_^’^ indicating the energy released when one equivalent of donor is oxidized (−106.720 kJ e^-^_eq_^-1^), where ΔG^0^_a_^’^ and ΔG^0^_d_^’^ represent the standard Gibbs free energies of the electron acceptor and electron donor half-reactions at pH 7.0, respectively; ΔG_p_ as the energy required to transform the carbon source into acetyl-CoA (2.900 kJ e^-^_eq_^-1^); and ΔG_pc_ as the energy required to convert acetyl-CoA into biomass carbon (assumed to be 18.8 kJ e^-^_eq_^-1^ here, with nitrogen supplied as ammonium). The fraction of electrons from the donor transferred to the electron acceptor for energy generation, denoted as (*f_e_*^0^), was calculated using **Equation 2**.

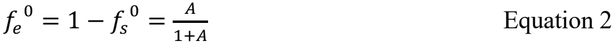

with *f_s_*^0^as the portion of electrons from the donor going into biomass synthesis calculated by **Equation 3**.

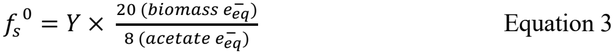

## QUANTIFICATION AND STATISTICAL ANALYSIS

### Data plotting

Unless otherwise noted, graphs were generated in OriginPro 2025 (OriginLab, USA).

### Analysis of substrates and products

Analytical measurements for CDW, HPLC, and protein determination were performed in technical duplicates. For amino acid analysis, four samples (three for *Pichia* sp. AP17) were collected from the steady-state period of the same reactor, and each sample was injected twice (Table S2).

### Statistical analysis

All plots and statistical significance tests were generated using OriginPro 2025 (OriginLab, USA). Differences in steady-state values among strains were evaluated using one-way ANOVA, followed by Tukey’s post hoc test, in OriginPro 2025. Trends over the operating period were evaluated by linear regression (slope ± SE, adjusted R², and p-value). A p-value < 0.05 was considered statistically significant.

