## supplementary information for "Advancing microbial protein production: screening for a high-efficiency acetate-assimilating yeast strain"

### Supplemental Information

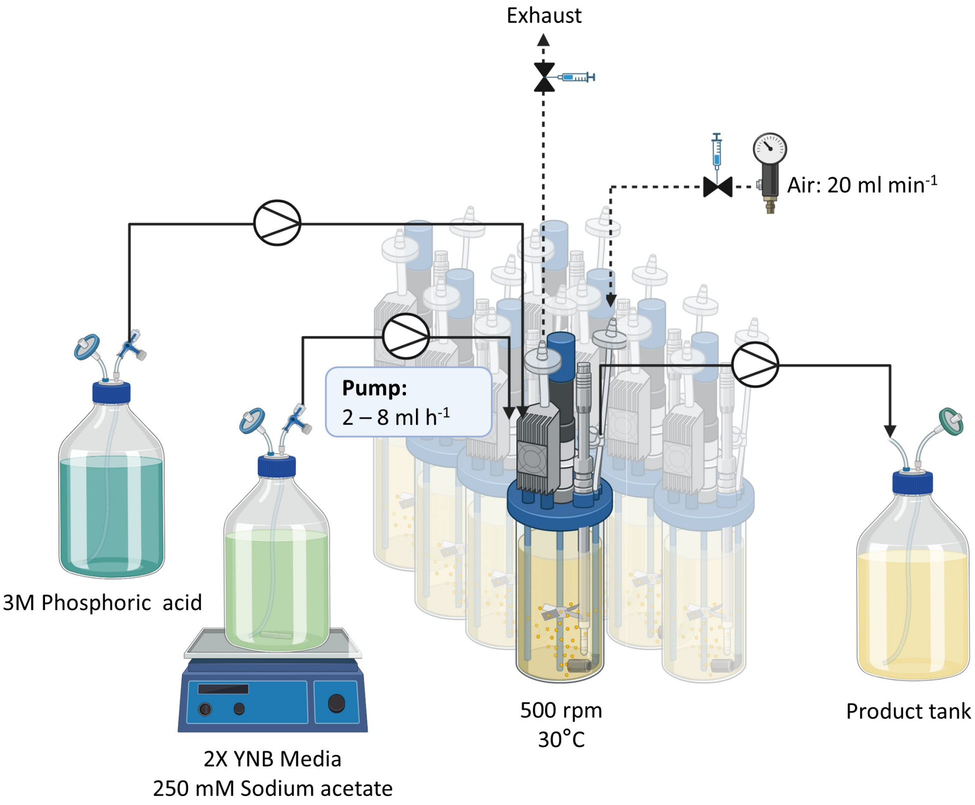


Figure S1. Set-up of the multi-parallel miniature stirred-tank bioreactor system. Eight 150-ml reactors (one depicted in front) were operated at 30°C and 500 rpm with continuous aeration at 1.5 bar. Sterile 2× YNB medium containing 250 mM sodium acetate was fed by a peristaltic pump at 2–8 mL h$^{-1}$ (setting the dilution rate of 0.017 – 0.067 h$^{-1}$ for a 120-ml working volume), while effluent was withdrawn to a product bottle. The pH (set to 5.5) was controlled by automatic addition of 3 M phosphoric acid. The exhaust line included a sampling port for off-gas analysis. Figure created with BioRender (biorender.com).

**Table S1.** Data for steady-state periods of growth for each yeast, related to Figure 2. Data is given as the mean value during the indicated periods ± standard deviation (n = d).

| No. | Strain | Maximum dilution rate ($h^{-1}$) | Operation days (d) | Biomass production rate ($g\ l^{-1}\ h^{-1}$) | Protein production rate ($g\ l^{-1}\ h^{-1}$) | Biomass yield ($g\ g_{acetate}^{-1}$) | Protein yield ($g\ g_{acetate}^{-1}$) | Protein content ($g_{protein}\ g_{biomass}^{-1}$) |
| --- | --- | --- | --- | --- | --- | --- | --- | --- |
| 1 | *C. jadinii* | 0.050 | 8 | 0.33 ± 0.02 | 0.11 ± 0.02 | 0.41 ± 0.03 | 0.14 ± 0.02 | 0.34 ± 0.04 |
| 2 | *Candida* sp. CP14 | 0.042 | 12 | 0.28 ± 0.05 | 0.06 ± 0.01 | 0.43 ± 0.07 | 0.10 ± 0.01 | 0.23 ± 0.05 |
| 3 | *Pichia* sp. AP17 | 0.042 | 6 | 0.26 ± 0.01 | 0.09 ± 0.01 | 0.37 ± 0.01 | 0.13 ± 0.01 | 0.34 ± 0.03 |
| 4 | *S. cerevisiae* | 0.050 | 6 | 0.23 ± 0.01 | 0.10 ± 0.01 | 0.25 ± 0.01 | 0.11 ± 0.01 | 0.44 ± 0.05 |
| 5 | *Y. lipolytica* | 0.050 | 6 | 0.21 ± 0.06 | 0.08 ± 0.02 | 0.19 ± 0.02 | 0.08 ± 0.01 | 0.39 ± 0.02 |
| 6 | *Geotrichum* sp. PF1[a] | 0.017 | 5 | 0.16 ± 0.02 | 0.02 ± 0.00 | 0.57 ± 0.06 | 0.06 ± 0.01 | 0.11 ± 0.02 |
| 7 | *Yarrowia* sp. KA1 | 0.050 | 8 | 0.14 ± 0.04 | 0.06 ± 0.01 | 0.19 ± 0.03 | 0.08 ± 0.02 | 0.41 ± 0.10 |
| 8 | *Pichia* sp. AP2 | 0.042 | 8 | 0.14 ± 0.03 | 0.05 ± 0.01 | 0.26 ± 0.03 | 0.10 ± 0.02 | 0.39 ± 0.10 |
| 9 | *M. pulcherrima* | 0.042 | 7 | 0.14 ± 0.02 | 0.04 ± 0.00 | 0.26 ± 0.03 | 0.07 ± 0.00 | 0.26 ± 0.03 |
| 10 | *K. lactis* | 0.042 | 7 | 0.12 ± 0.01 | 0.04 ± 0.00 | 0.22 ± 0.01 | 0.06 ± 0.01 | 0.29 ± 0.03 |
| 11 | *Cyberlindnera* sp. FK | 0.017 | 8 | 0.03 ± 0.00 | 0.01 ± 0.00 | 0.12 ± 0.01 | 0.03 ± 0.00 | 0.24 ± 0.04 |

[a] During continuous cultivation, *Geotrichum* sp. PF1 showed attachment to the sparger and stirrer and formed aggregates in the later phase of cultivation, whereas the early phase was unaffected. Steady-state samples were taken before this became noticeable. Because detached or aggregated biomass can bias dry-weight measurements, biomass-based values for this strain should be interpreted with caution.

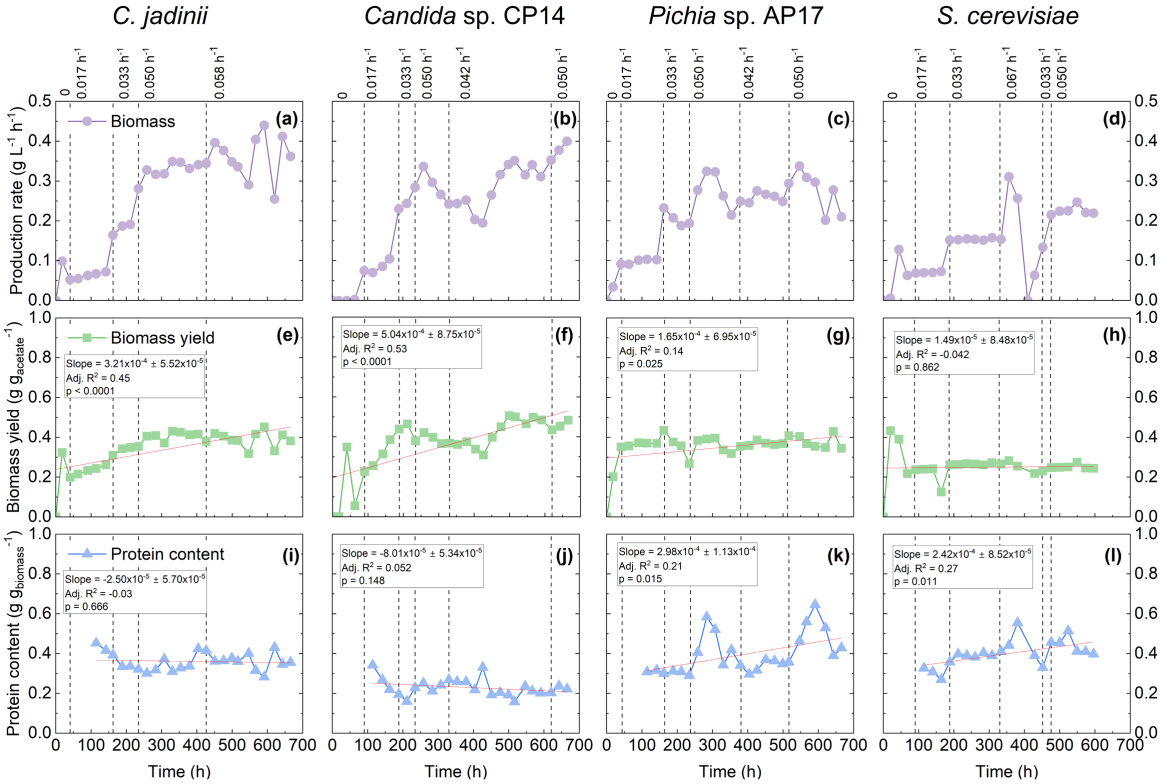


Figure S2. Statistical evaluation of long-term cultivation trends for four yeast strains using linear regression. To assess the directional changes in physiological parameters over the 700 h cultivation period, linear regression analysis was performed on biomass yield (e-h) and protein content (i-l). Red lines represent the linear regression fits. Detailed regression parameters, including the slope (± SE), adjusted coefficient of determination (Adj. $R^2$), and statistical significance (*p*-value), are annotated in the respective panels. Vertical dashed lines mark the shifts in operating conditions (dilution rates, $h^{-1}$) as indicated at the top of each column.

**Table S2.** Essential amino acid composition of each strain, related to Figure 5. Amino acids were analyzed in four samples collected during steady state from a single reactor (three for *Pichia* sp. AP17), each injected twice. Values are means ± standard deviation of the sample means ($mg\ g_{biomass}^{-1}$).

| **Amino acid** | ***C. jadinii*** | ***Candida* sp. CP14** | ***Pichia* sp. AP17** | ***S. cerevisiae*** |
| --- | --- | --- | --- | --- |
| **Essential amino acids** | | | | |
| Histidine | 7.2 ± 1.1 | 3.2 ± 0.6 | 5.7 ± 0.4 | 7.4 ± 1.2 |
| Isoleucine | 31.9 ± 3.0 | 25.6 ± 3.9 | 31.9 ± 1.8 | 33.8 ± 5.7 |
| Leucine | 37.2 ± 5.2 | 36.3 ± 5.8 | 40.7 ± 4.8 | 45.9 ± 5.2 |
| Lysine | 27.8 ± 3.1 | 19.0 ± 2.8 | 25.0 ± 1.3 | 28.1 ± 4.3 |
| Methionine | 1.3 ± 0.3 | 2.4 ± 0.3 | 3.4 ± 0.3 | 3.1 ± 0.7 |
| Phenylalanine | 12.9 ± 4.5 | 16.2 ± 2.1 | 16.7 ± 2.3 | 18.9 ± 3.1 |
| Threonine | 9.1 ± 3.1 | 11.3 ± 1.4 | 11.8 ± 1.6 | 13.2 ± 2.2 |
| Tryptophan | 6.6 ± 0.7 | 5.2 ± 0.7 | 5.5 ± 1.0 | 6.5 ± 1.0 |
| Valine | 31.0 ± 2.7 | 15.1 ± 2.2 | 25.3 ± 3.7 | 25.7 ± 3.8 |
| Cysteine [a] | n.d. | n.d. | n.d. | n.d. |
| **Sum of essential amino acids [b]** | **164.9 ± 21.9** | **134.2 ± 18.4** | **166.1 ± 16.2** | **182.5 ± 26.9** |

[a] Cysteine was not detected (n.d.) in any sample.

[b] Mean ± SD of the per-sample sums of the nine essential amino acids listed (i.e., the amino acids were first summed within each sample, then averaged across samples); only the amino acids listed were measured. Concentrations were calculated from a linear calibration ($1/x^2$ weighting) restricted to the concentration range of the samples. One *Pichia* sp. AP17 sample with a signal of about 1% of the other samples was excluded.
